# Thermal preferences and sleep physiology across the menstrual cycle: a real-world study of naturally cycling women using a temperature-controlled mattress cover

**DOI:** 10.64898/2026.11.30.769802

**Authors:** Logan Tucker, Jonathan Zwiebel, Akshita Panigrahi

**Affiliations:** Orion Longevity, San Francisco, CA, USA

**Keywords:** menstrual cycle, luteal phase, thermoregulation, sleep, wearables

## Abstract

Sleep disruption during the luteal phase, marked by less rapid eye movement (REM) sleep and more nocturnal awakenings, is commonly attributed to changes in thermoregulation. Despite this, women’s thermal preferences for sleep across the menstrual cycle remain poorly understood. We analyzed 31,594 nights from 318 women with no recorded contraceptive use, linking wearable measurements and self-reported menstrual cycles to the temperatures they selected on a water-circulating mattress cover that regulates sleep surface temperature. Relative to a follicular reference, luteal wrist temperature rose by 0.26 °C and heart rate by 2.2 beats/min, while wearable-estimated total sleep and REM sleep decreased by 5.0 and 3.5 min/night, respectively. During the final five premenstrual nights, wake after sleep onset increased by 3.1 min (95% CI, 0.9–5.3) and chosen bedtime temperatures by 0.78 °C (95% CI, 0.29–1.27), compared with 15–20 days before menstruation. The cohort rise in average chosen circulating water temperature occurred 5 days after the heart-rate rise (95% CI, 1–8) and 4 days after the wrist-temperature rise (1–6). In exploratory analyses of 75 cycles from 38 women, larger increases in chosen temperature during the final premenstrual week accompanied greater deep-sleep losses relative to each cycle’s follicular baseline. Associations were consistent for temperatures chosen for bedtime (Spearman *r* = −0.30), early and later in the night, and their average (*r* = −0.32). These findings characterize the timing and magnitude of changing thermal preferences and their relationship to sleep disruption, and lay the groundwork for controlled trials testing whether specific overnight temperature schedules can preserve sleep during the luteal phase.

## Introduction

The menstrual cycle is a recurring source of sleep disruption in women. Sleep quality declines in the days preceding menstruation, particularly during the late luteal phase (1). In an actigraphy study of 163 midlife women who were still menstruating, sleep in the final premenstrual week was 25 min shorter, and sleep efficiency about 5 percentage points lower, than in the preceding week (2). Polysomnographic studies show reduced rapid eye movement (REM) sleep during the luteal phase (3–5). One proposed explanation is that the elevated nocturnal body temperature of the luteal phase reduces REM sleep. Because thermoregulatory heat loss is suppressed during REM sleep, a warmer body may spend less time in REM to maintain its capacity for heat dissipation (6, 7).

Sleep and thermoregulation are intimately linked (8). The redistribution of heat from the body’s core to its periphery is among the strongest physiological predictors of how rapidly sleep begins (9). Both sleep initiation and maintenance are remarkably sensitive to changes in skin temperature. Warming the skin by only 0.78 °C accelerates sleep onset (10), and raising skin temperature by just 0.4 °C, without altering core body temperature, reduces nocturnal wakefulness and shifts sleep toward deeper stages (11). Ambient conditions also influence sleep: excessive environmental heat disrupts sleep continuity and reduces REM and slow-wave sleep (12), whereas enhancing conductive heat loss through the mattress increases slow-wave sleep (13). The thermal environment is therefore a modifiable determinant of sleep quality.

The luteal phase works against the nightly decline in core body temperature that accompanies typical sleep. The hormone progesterone rises after ovulation, acting on thermoregulatory centers in the hypothalamus to raise core body temperature (7) and attenuate its nocturnal decline (3). Crucially, this elevation reflects a shift in the temperature the body actively defends rather than simply an increase in body heat. The thresholds for heat-loss responses, such as sweating, and heat-production responses, such as shivering, shift to higher body temperatures (7, 14). Thus, although a warmer body might intuitively be expected to seek cooler surroundings, the thermoregulatory system is defending a higher temperature rather than attempting to restore its earlier baseline. Women may consequently prefer warmer surroundings even as their core body temperature rises. Consistent with this interpretation, laboratory studies found that women began dressing earlier and selected heavier clothing (15) and chose warmer room temperatures during the luteal phase (16).

Despite the central role of thermoregulation in sleep and the sleep disturbances that accompany the luteal rise in body temperature, research on menstrual variation in thermal sensations and preferences has largely focused on waking behavior (15–17). Whether these behavioral changes extend to overnight temperature selection under habitual sleeping conditions, and when they occur across the cycle, remain poorly understood. Similarly, wearable studies have characterized menstrual variation in nocturnal physiology and sleep at home (18, 19), but whether women’s sleeping temperature preferences coincide with or follow these physiological and sleep changes remains largely unknown.

Here, we combined longitudinal menstrual records with wearable-derived measures of nocturnal physiology and sleep across 31,594 nights from 318 women. We also analyzed data from the Orion Sleep System (Orion Longevity Inc., San Francisco, CA), a temperature-controlled mattress cover that regulates the sleeping surface temperature by circulating heated or cooled water through embedded channels. Women programmed their preferred water temperatures for different sections of the night before sleep using the device’s companion mobile app, providing a behavioral measure of their overnight thermal preferences. Using within-woman comparisons, we examined how selected temperatures varied across the menstrual cycle, their timing relative to physiological and sleep changes, and whether the magnitudes of these changes covaried. We found that women predominantly selected higher temperatures during the luteal phase, with bedtime settings 0.78 °C higher in the days preceding menstruation than at midcycle. The rise in selected overnight temperatures lagged the rises in wrist temperature and sleeping heart rate by approximately four and five days, respectively. These findings reveal a temporal structure in women’s sleeping temperature preferences that physiological measurements and conventional menstrual phase comparisons alone would not capture.

## Results

### Cohort and measurements

We analyzed 31,594 nights from 318 adult women with menstrual flow logs and no recorded contraceptive use (June 2025–November 2026). Median age and cycle length were 38 years (interquartile range [IQR], 33–44) and 28 days (26–30). Wearables provided physiological and sleep estimates.

A subset used a temperature-controlled smart sleep system. Piezoelectric strip sensors embedded in the mattress cover recorded body movements. Outbound water temperature, measured at the bedside unit’s outlet before circulation through soft channels beneath the sleep surface, served as a sleep-surface temperature proxy. These measurements were available for 157 women, and preprogrammed water-temperature schedules for 160 (Table S1).

Nights were aligned to the start of self-reported menstrual bleeding. The calendar-estimated luteal phase comprised the final 14 premenstrual nights. The follicular reference combined the first five nights from menstrual onset with later nights 15–25 days before the next period. Because follicular length generally varies more than luteal length, backward counting helps align the estimated luteal phase (20). Backward alignment required completed 21–35-day cycles to limit misalignment from missed or additional bleeding logs; menstrual nights required only bleeding onset. Restricting menstrual nights to 21–35-day cycles preserved the direction of phase contrasts (Table S3). Trajectories averaged participant-centered measurements with centered seven-day smoothing; confidence intervals used resampling of women (Materials and Methods).

### Wrist temperature, heart rate, and breathing rate increased, and sleep duration decreased in the luteal phase

Standardized by each woman’s night-to-night SD, cohort wrist-temperature, sleeping-heart-rate, and breathing-rate trajectories peaked 0.42–0.63 SD above their respective means between days −7 and −5 (Fig. 1). Relative to the follicular reference, luteal wrist temperature was 0.26 °C higher (95% CI, 0.23–0.30; 67 women), heart rate was 2.2 beats/min higher (2.0–2.5; 159 women), and breathing rate was 0.29 breaths/min higher (0.25–0.33; 162 women). Heart rate variability was 2.4 ms lower (1.6–3.1; 102 women; all *P* < 0.001).

**Fig. 1.**
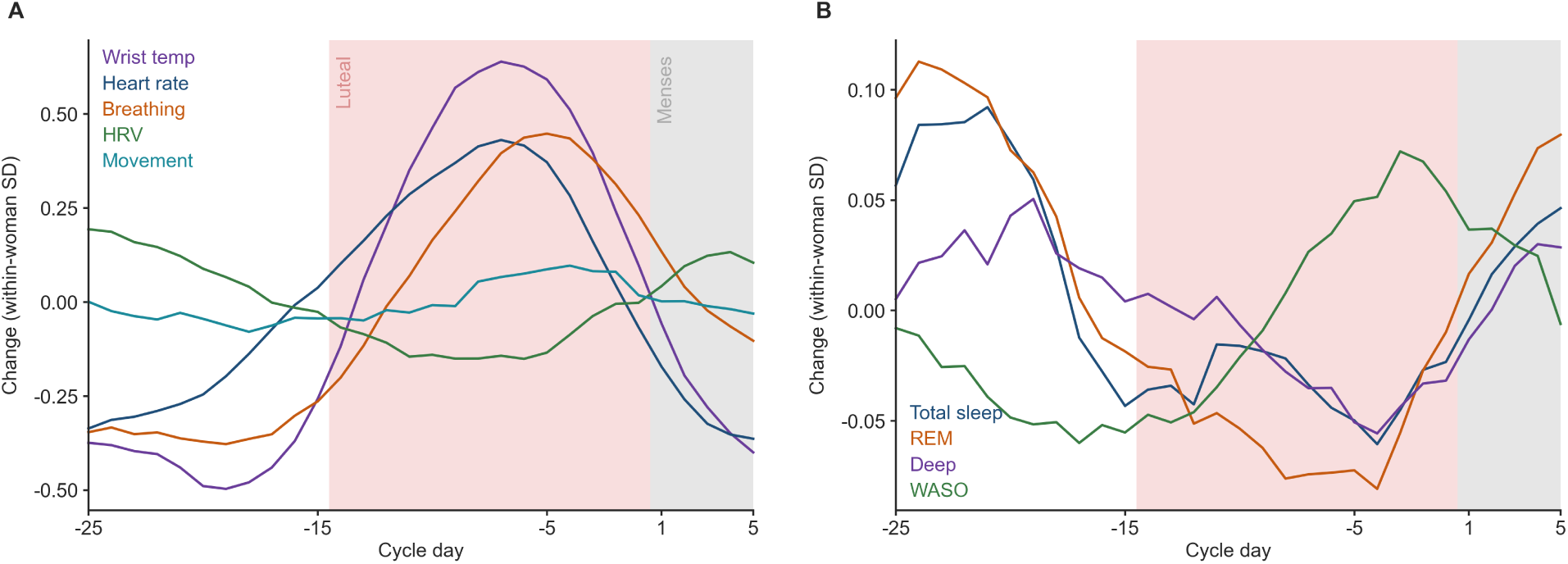
Physiological and sleep signals across the menstrual cycle on a common scale. (A) Wrist temperature, sleeping heart rate, breathing rate, heart rate variability (HRV) and bed movement. (B) Total sleep, REM sleep, deep sleep and wake after sleep onset (WASO). Each night is expressed as the change from the woman’s own mean, divided by her own night-to-night SD, both taken over all her nights from day −25 to day 5. Values were averaged within each woman for each cycle day and then across women, so that each woman carries equal weight, and the cohort curve was smoothed with a centred 7-day moving average. Points are shown where the 7-day window holds at least 100 nights. Negative days count back from the next period, and days 1 to 5 count forward from its start. Pink, luteal phase (days −14 to −1); grey, menses (days 1 to 5). Women per line, 68 for wrist temperature, 165 for heart rate, 169 for breathing rate, 106 for HRV, 117 for movement, 182 for total sleep and 168 for REM sleep, deep sleep and WASO.

Luteal wearable-estimated REM sleep was 3.5 min shorter per night than in the follicular reference (95% CI, 2.2–4.9; 162 women; *P* < 0.001). Total sleep decreased by 5.0 min (2.2–7.8; 175 women), and deep sleep decreased by 1.1 min (0.3–2.0; 162 women; Fig. 2).

**Fig. 2.**
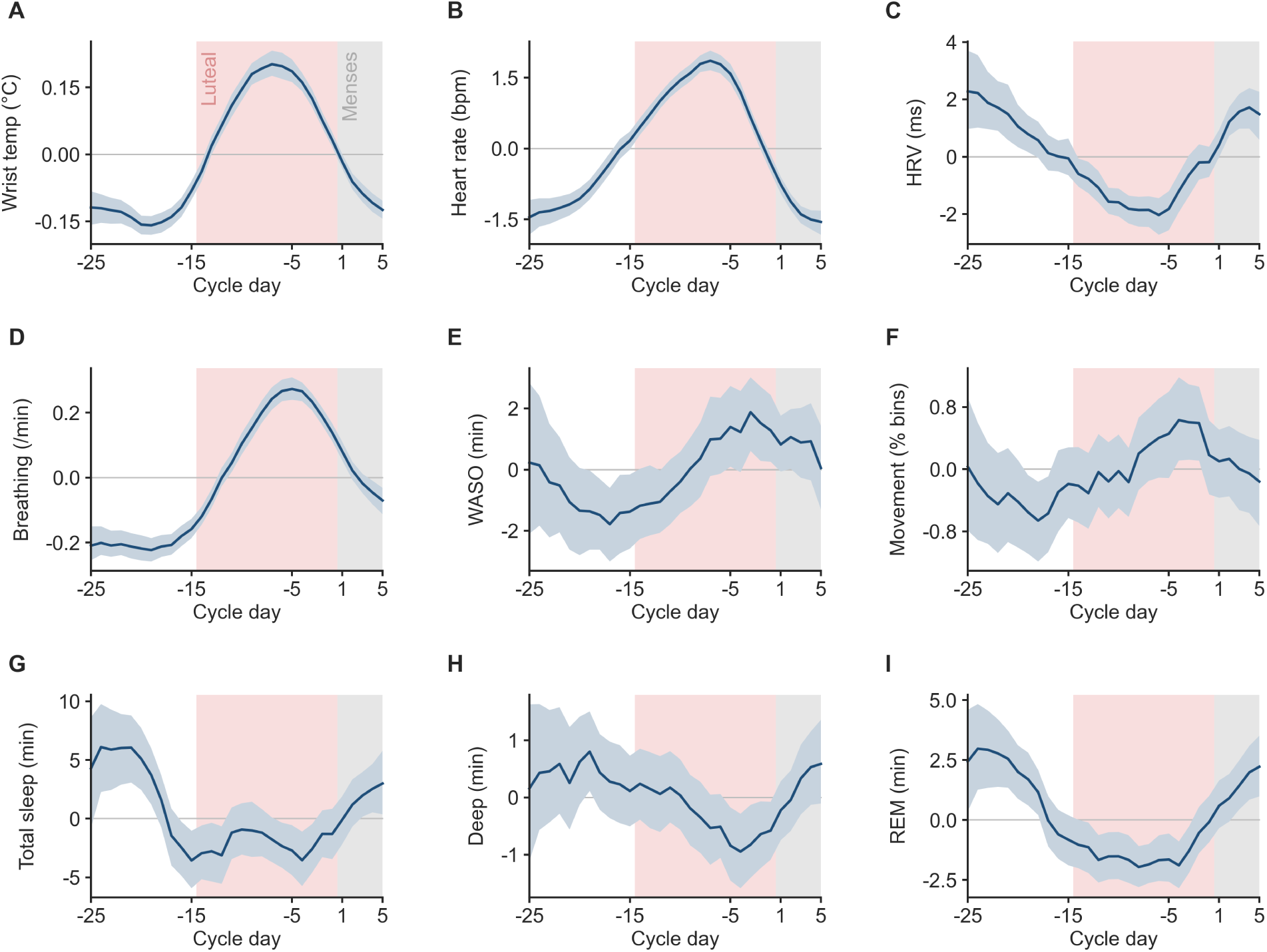
Physiological and sleep signals across the menstrual cycle in measured units. (A) Wrist temperature (°C), (B) sleeping heart rate (beats/min), (C) HRV (SDNN, ms), (D) breathing rate (breaths/min), (E) WASO (min), (F) bed movement, the percentage of 30-s in-bed intervals during the main sleep period that contained movement (percentage points), (G) total sleep (min), (H) deep sleep (min) and (I) REM sleep (min). Each value is the change from the woman’s own mean, so zero (grey line) represents her usual night. Lines show the mean across women, each weighted equally, smoothed with a centred 7-day moving average; bands show 95% bootstrap intervals (500 resamples of women). Points are shown where the 7-day window holds at least 100 nights. Day numbering and shading as in Fig. 1; unshaded days −25 to −15 fall in the follicular phase. Panels include 68 women (9,607 nights) in A, 165 (22,906) in B, 106 (13,529) in C, 169 (22,210) in D, 168 (23,300) in E, H and I, 117 (7,280) in F and 182 (26,273) in G.

During the final five premenstrual nights, wake after sleep onset (WASO) was 3.1 min higher than during days −20 to −15 (95% CI, 0.9–5.3; 147 women), with 0.12 additional awakenings lasting at least 5 min per night (*P* = 0.01). Mattress-derived movement was lowest on day −18, in the late follicular phase, and highest on day −4, in the late luteal phase (Fig. 2F). Alternative cycle alignment gave similar profiles (Figs. S1 and S2).

Excluding menstrual nights from the follicular reference, the whole-phase WASO increase was 1.8 min (95% CI, 0.1–3.5; 155 women; *P* = 0.04), compared with 0.3 min (*P* = 0.65) when menses was included. REM and total sleep remained lower by 3.1 min (1.7–4.6; 155 women) and 4.9 min (2.0–7.9; 168 women), respectively. The deep-sleep contrast was −0.9 min (−1.8 to 0.0; 155 women; *P* = 0.05; Table S3).

### Wrist temperature increased in 95% of women, and REM sleep decreased in 72% in the luteal phase

Among women with at least five nights in each phase, luteal–follicular comparisons indicated higher wrist temperature in 95%, higher heart rate in 92%, faster breathing in 91%, and lower heart rate variability in 78% (64–170 women per measure; Fig. 3). REM sleep decreased in 72%, total sleep in 63%, and deep sleep in 62%, whereas WASO increased in 54%. These percentages count women whose luteal average was higher or lower than their follicular average, regardless of magnitude. Median changes were +0.28 °C for wrist temperature, +2.3 beats/min for heart rate, and −3.0 min for REM sleep. To assess repeatability, we estimated each woman’s luteal–follicular change in two alternating groups of cycles. Correlations between these estimates across women were highest for wrist temperature (*r* = 0.42) and movement (*r* = 0.45; Table S4).

**Fig. 3.**
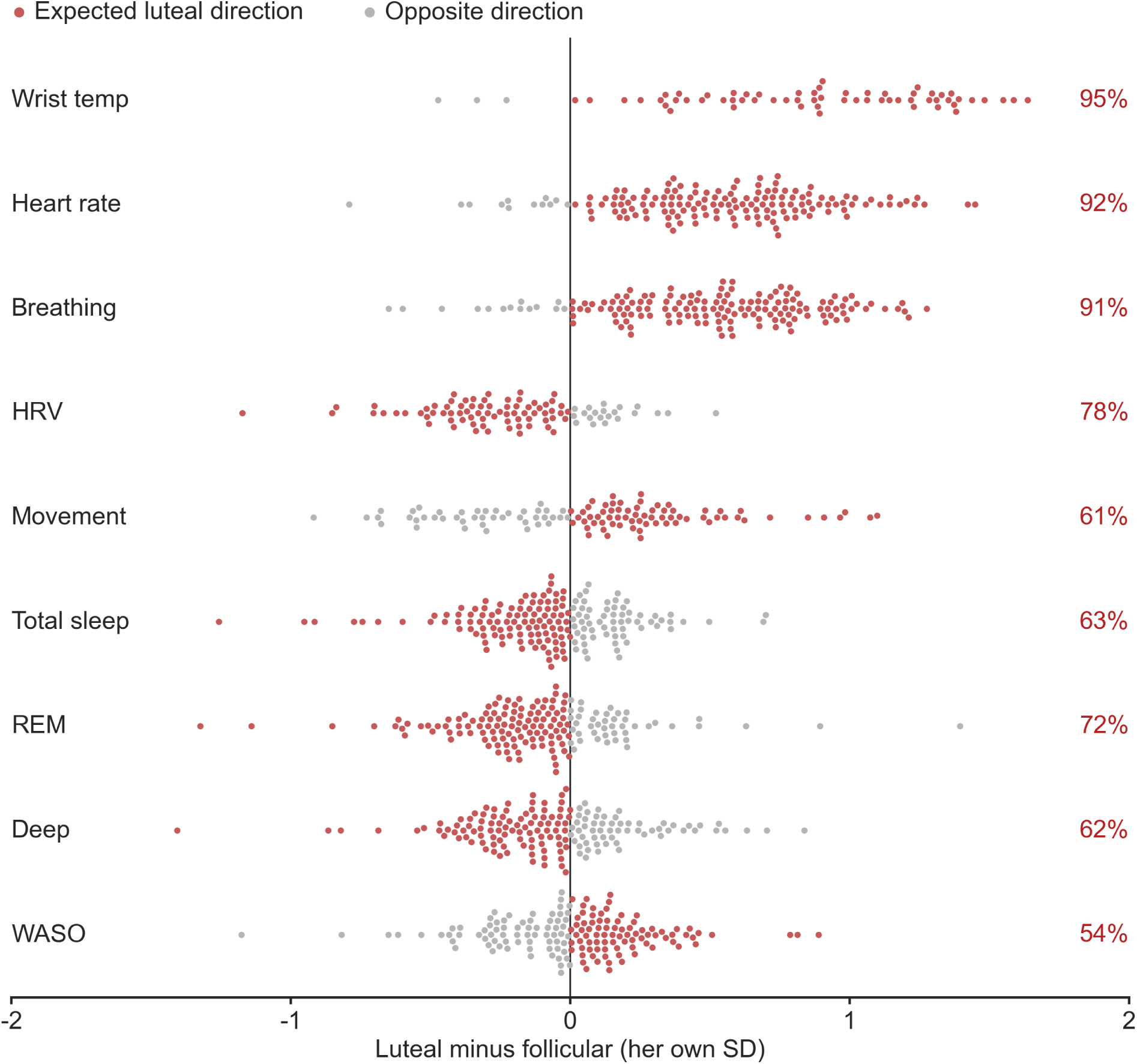
Direction and size of each woman’s luteal shift. Each dot is one woman, her luteal mean (days −14 to −1) minus her follicular mean (days 1 to 5 and −25 to −15), divided by her own night-to-night SD, among women with at least 5 nights of that measure in each phase. Red, a shift in the expected luteal direction (higher wrist temperature, heart rate, breathing rate, movement and WASO; lower HRV, total sleep, REM sleep and deep sleep); grey, a shift in the opposite direction. Percentages at right give the share of women in each row shifting in the expected direction, regardless of magnitude. Dots sit at each woman’s exact shift and are spread vertically only to limit overlap. Women per row, 64 for wrist temperature, 155 for heart rate, 157 for breathing rate, 95 for HRV, 111 for movement, 170 for total sleep and 157 for REM sleep, deep sleep and WASO.

On days 6–14 from menstrual onset (typically the postmenstrual follicular phase), wrist temperature, breathing rate, and heart rate were below each woman’s overall nightly mean in 98%, 91%, and 80% of women, respectively. Total sleep and REM sleep were above their means in 63% and 64%, whereas WASO was below its mean in 59% (Fig. S3).

The increase in sleeping heart rate during the final 14 nights before menstruation, relative to the follicular reference, was smaller with increasing age (Spearman *r* = −0.27; 95% CI, −0.42 to −0.11; 155 women; *P* = 0.001). Figure S4 shows profiles for age groups 18–33, 34–38, 39–43, and 44–57 years.

### Bedtime set points were 0.78 °C higher in the late luteal phase

Women programmed water temperatures (Fig. 4A) using the companion mobile app (Fig. 4B); recurring schedules could be modified for individual or subsequent nights. The bedtime set point prepared the bed before entry and applied through expected sleep onset; the nighttime set point covered roughly the first half of planned sleep.

**Fig. 4.**
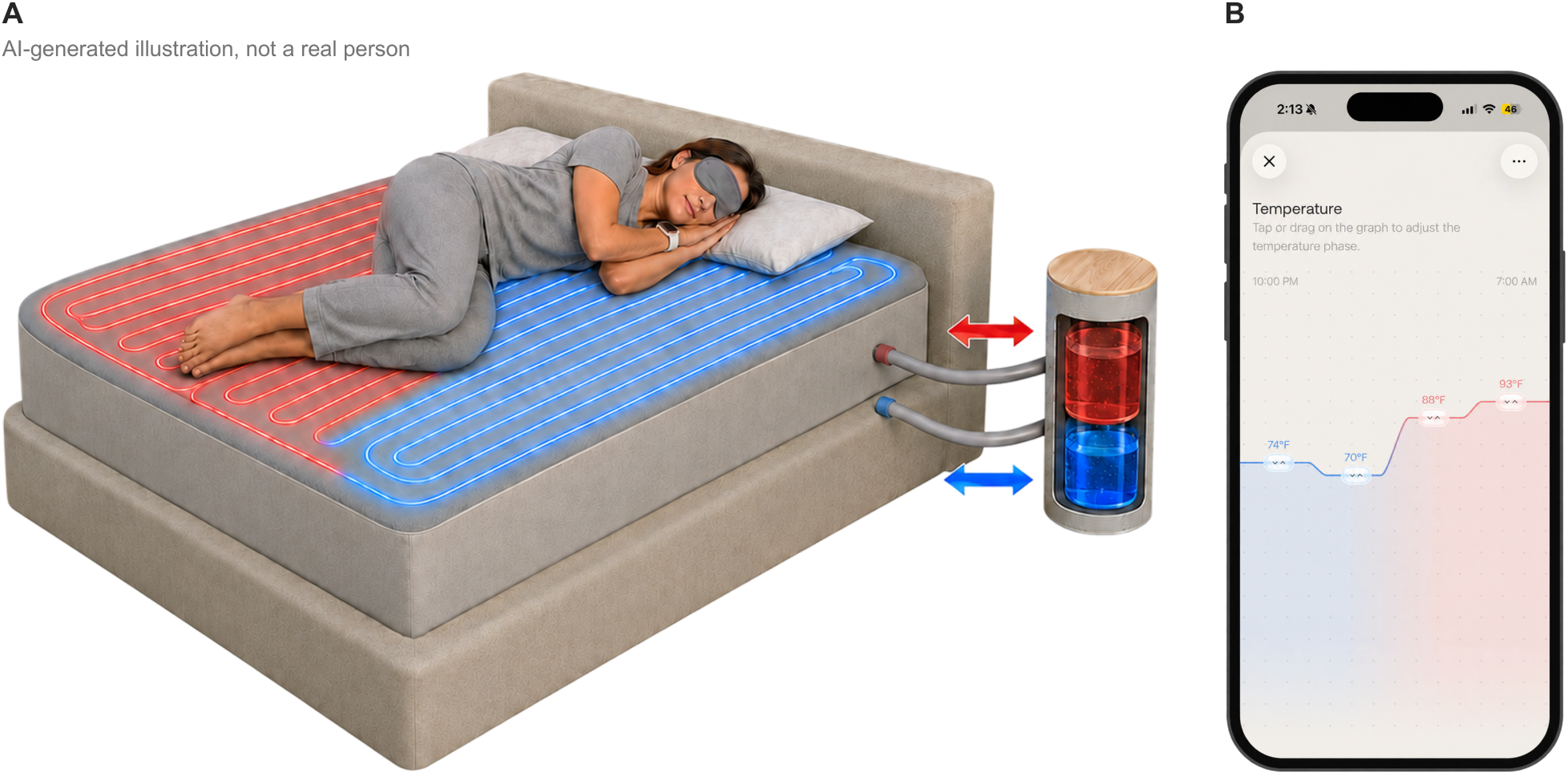
The temperature-controlled mattress cover and its companion app. (A) A bedside unit heats or cools water and pumps it through channels in the mattress cover beneath the sleeper; the water returns to the unit in a continuous loop. Panel A is an AI-generated illustration, not a photograph. The person shown is computer-generated and fictional, does not depict or resemble any real individual, and no human participant, volunteer or author was photographed. The bed is a stylized rendering drawn to show how heated or cooled water circulates from the bedside unit through the cover. (B) The temperature schedule in the companion mobile app, in which the set point for each time-block of the night is adjusted by tapping or dragging on the graph. The schedule shown runs 74, 70, 88 and 93 °F (23.3, 21.1, 31.1 and 33.9 °C) from 10:00 PM to 7:00 AM.

During the final five nights before menstruation, bedtime set points were 0.78 °C higher than the 15–20 days before menstruation (days −20 to −15; 95% CI, 0.29–1.27; 100 women; Fig. 5). Across the 14 premenstrual nights, 62% of women had higher mean bedtime set points and 68% higher mean nighttime set points than their follicular reference (117 women).

**Fig. 5.**
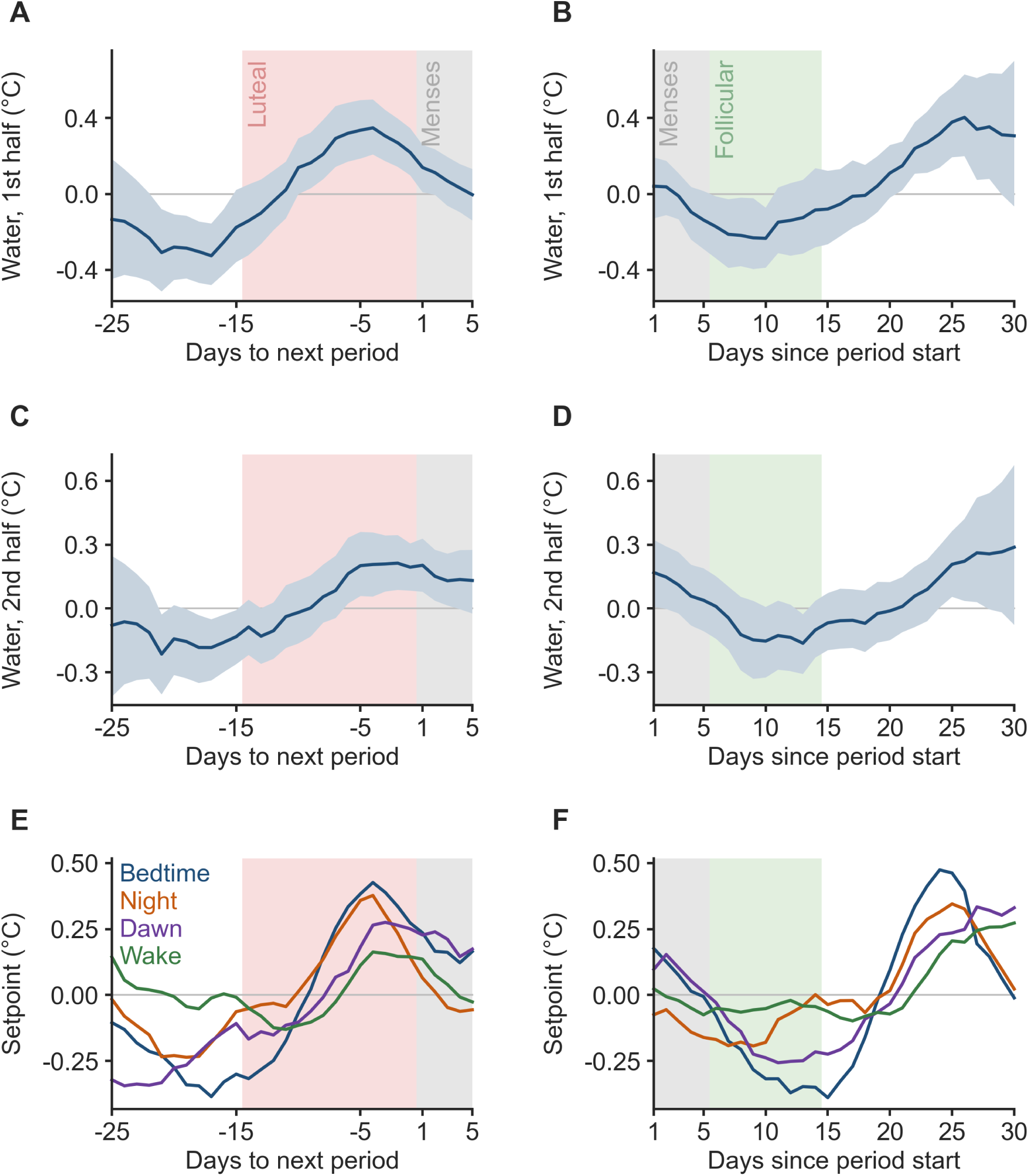
Bed temperature across the menstrual cycle, counted from either end of the period. Outbound water temperature in (A and B) the first half and (C and D) the second half of the night, and (E and F) the programmed bedtime (dark blue), nighttime (orange), dawn (purple) and wake (green) set points, each as the change in °C from the woman’s own mean. The wake set point is shown only on nights it was switched on. Left, days counted back from the next period (pink, luteal; grey, menses); right, days counted forward from the start of the period (grey, menses, days 1 to 5; green, follicular phase after menses, days 6 to 14), each woman centred on her own mean over the nights on that axis. Lines show the mean across women, each weighted equally, smoothed with a centred 7-day moving average; bands in A to D show 95% bootstrap intervals (500 resamples of women). Panels in each row share one scale. Water temperature, 116 to 117 women; set points, 119 to 121 women.

Averaging bedtime set points, nighttime set points, and dawn set points equally, the luteal-minus-follicular difference was 0.41 °C without menstrual nights in the reference (95% CI, 0.20–0.63; 104 women), compared with 0.21 °C when those nights were included (Table S3).

In the final five premenstrual nights, outbound water was 0.67 °C warmer in the night’s first half (95% CI, 0.33–0.98; 93 women) and 0.44 °C warmer in its second half (0.15–0.73) than on days −20 to −15. Water temperatures rose before menstruation whether nights were counted forward from bleeding onset or backward from the next period. Follicular versus luteal means were 24.7 versus 24.9 °C for bedtime set points, 23.0 versus 23.3 °C for nighttime set points (difference, +0.29 °C; 95% CI, 0.07–0.50; 119 women), and 24.8 versus 25.0 °C for dawn set points. Absolute outbound temperatures appear in Fig. S5. Manual overnight adjustments showed no clear increase alongside warmer programmed settings (late-luteal versus mid-cycle difference, −0.09 adjustments/night; 95% CI, −0.25 to 0.07; 97 women).

Scheduled set points changed on 8–17% of consecutive-night comparisons per time block (median magnitude, 1.6 °C; IQR, 0.6–3.7; 3,409 changes). The largest excess of warming over cooling changes occurred 6 days before menstruation for bedtime set points (7.9% vs. 5.5% of compared nights) and 11 days before for nighttime set points (9.6% vs. 7.1%; Fig. 6). Cooling overtook warming by day −3 for nighttime set points and on menstrual day 2 for bedtime set points. When each woman was weighted equally, warming changes still outnumbered cooling changes in the luteal phase for every time block, and the bedtime excess nearly doubled at its peak 8 days before menstruation (10.2% vs. 5.5% of compared nights). Cooling changes then rebounded to exceed warming changes on the first day of menses for both bedtime (7.7% vs. 7.2%) and nighttime set points (9.2% vs. 8.2%; Fig. S6).

**Fig. 6.**
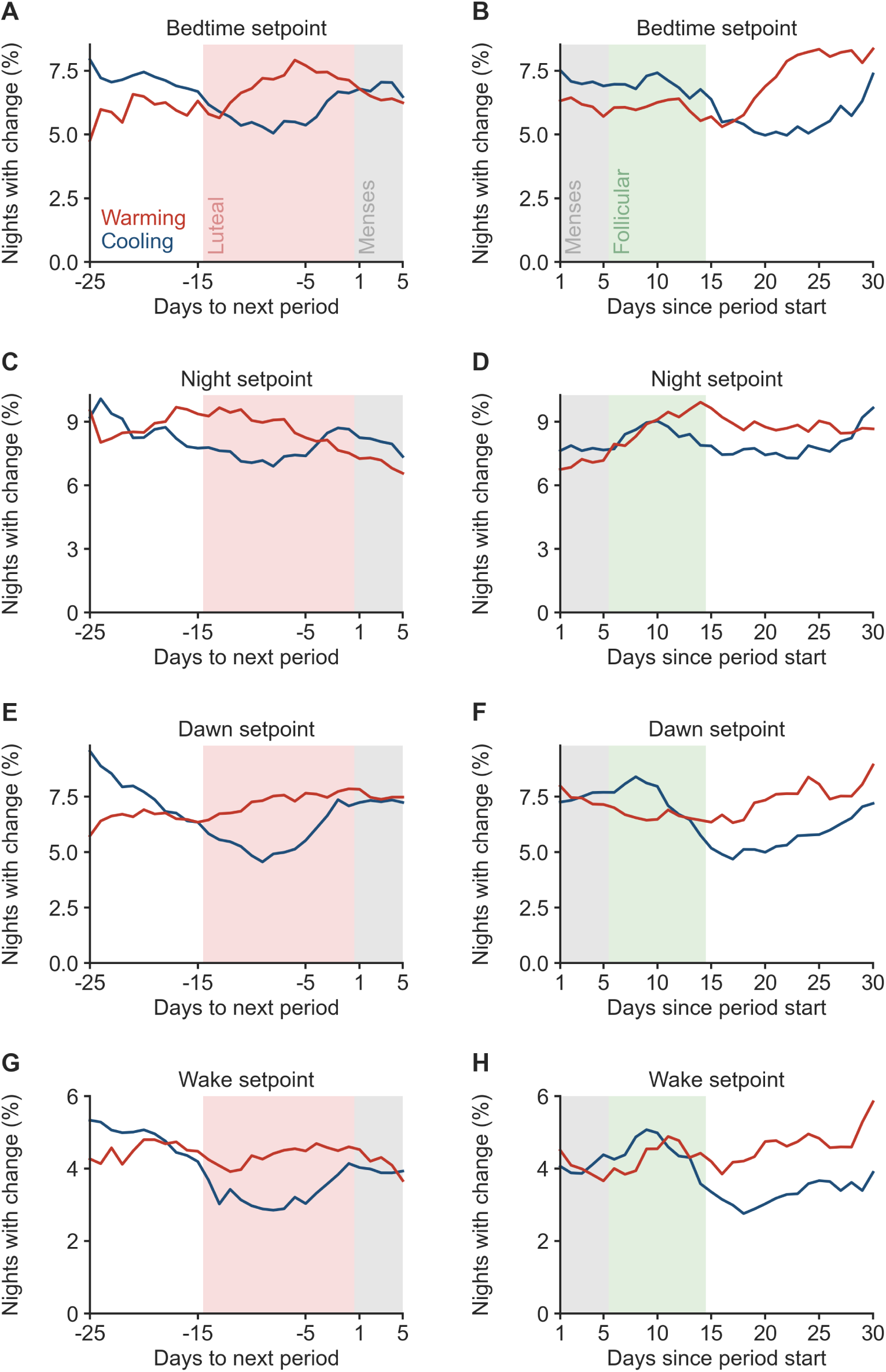
Night-to-night changes in the starting temperature of each time-block. Percentage of nights on which the (A and B) bedtime, (C and D) nighttime, (E and F) dawn and (G and H) wake time-block started at a warmer (red) or cooler (blue) temperature than on the previous night, by 0.1 °C or more. The starting temperature is the first temperature the bed ran for that time-block, as logged by the device. Each point pools changes and compared nights across women over a centred 7-day window (truncated at the axis ends) and is shown where the window holds at least 100 compared nights. Left, days counted back from the next period; right, days counted forward from the start of the period; shading as in Fig. 5. Panels in each row share one scale. Bedtime, nighttime and dawn, 115 to 117 women; wake, 110 women.

### The rise in programmed water temperatures lagged heart rate and wrist temperature by 4–5 days

We compared each physiological trajectory with the mean programmed set point (“temp control”) in women with at least 10 nights of set point data and 10 nights of that physiological measure (Fig. 7). Figure S7 uses all women meeting the 10-night threshold for each measure, including physiological data from women without mattress-cover recordings. Whole-curve matching estimated a 3.9-day lag behind heart rate (95% CI, 0.4–5.8; 65 women). The wrist-temperature estimate was 3.2 days (−0.4 to 5.1; 25 women), with an interval including no lag.

**Fig. 7.**
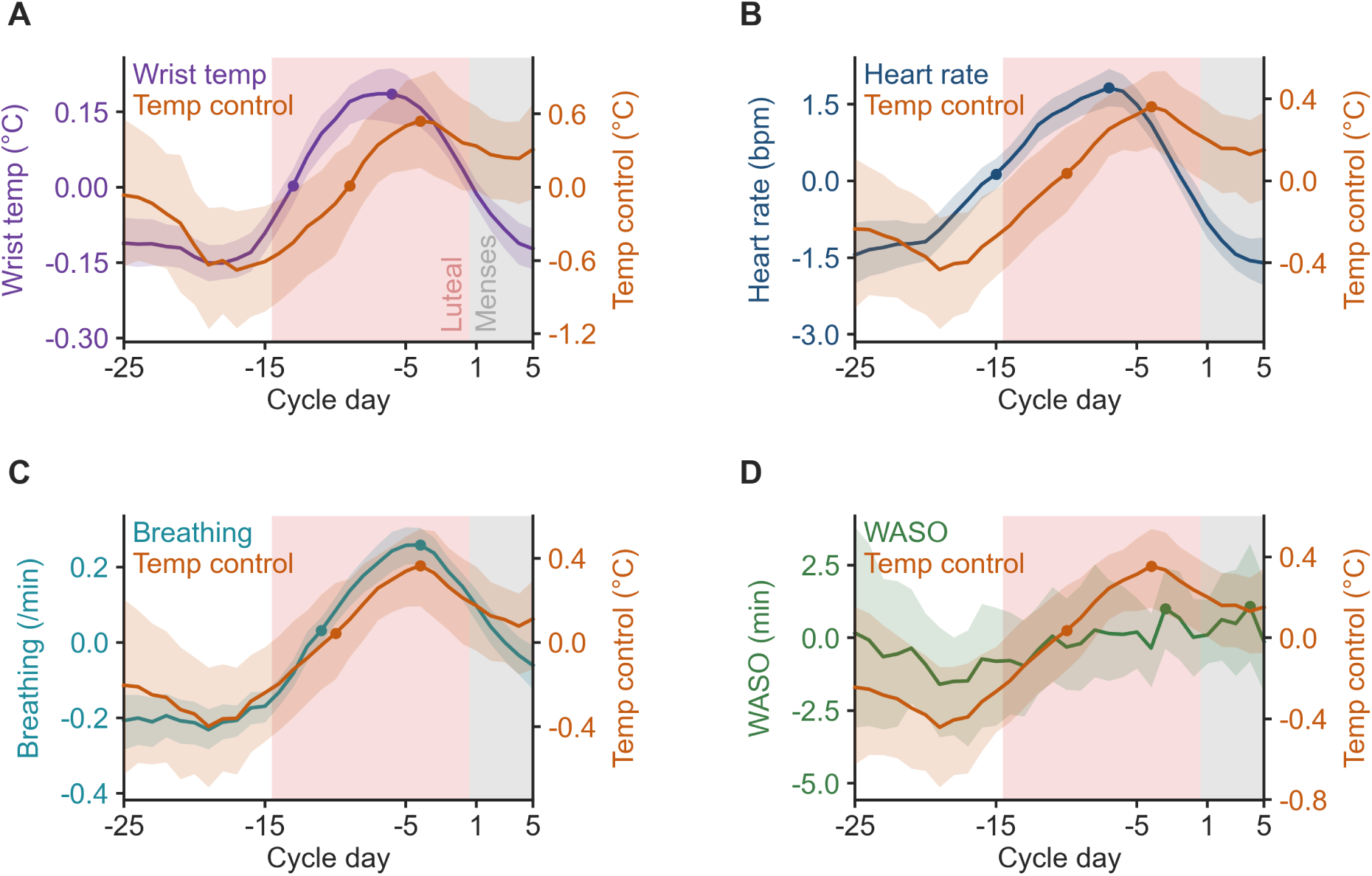
Programmed bed temperature alongside body temperature, heart rate, breathing rate and night waking in the same women. Change from the woman’s own mean in (A) wrist temperature (°C), (B) sleeping heart rate (beats/min), (C) breathing rate (breaths/min) and (D) WASO (min), left axes, each overlaid with temp control (orange, right axes), the mean of her programmed bedtime, nighttime and dawn set points as a change in °C from her own mean. In each panel both curves come from the same women, those with at least 10 nights of that signal and 10 nights of set points (A, 25 women; B and C, 65; D, 67). Dots mark each curve’s rise, the last day it crossed upward through zero before its peak, and its peak day. Lines show the mean across women, each weighted equally, smoothed with a centred 7-day moving average; bands show 95% bootstrap intervals (500 resamples of women). The two axes in each panel are scaled so that their zeros align. Shading as in Fig. 1. Points are shown where the 7-day window holds at least 100 nights, except the temp control point at day −25 in A (88 nights).

The zero line represents women’s usual nightly levels after centering each woman’s data on her mean. We defined each cohort curve’s rise as its last crossing from below to above zero before the peak. The set point curve crossed 5 days after heart rate (95% CI, 1–8) and 4 days after wrist temperature (1–6). The set point peak occurred 3 days after the heart-rate peak, with an uncertain difference (−1 to 5). Set points trailed heart rate in 34 of 55 women (62%), more than expected under phase-randomized surrogate series (exploratory analysis; *P* = 0.04).

Using the bedtime set point alone yielded a 4.0-day lag behind heart rate (95% CI, −0.3 to 6.4); using the bedtime set point and nighttime set point together yielded 3.1 days (0.4–4.9). Lags relative to breathing rate (0.4 days; −4.5 to 2.8; 65 women) and heart rate variability (1.2 days; −3.6 to 5.0; 37 women) were uncertain. Sleep and movement lags could not be localized within the search range (Table S2).

### Larger late-luteal set point increases accompanied greater losses of deep sleep

In exploratory analyses, we treated each qualifying cycle as an independent observation and expressed changes in programmed temperature, physiology, and sleep relative to that cycle’s follicular baseline (days −25 to −15, excluding menses). During the final week before menstruation (days −7 to −1), larger bedtime set point increases accompanied greater deep-sleep losses (Spearman *r* = −0.30; 95% CI, −0.51 to −0.07; *P* = 0.008; 75 cycles from 38 women). The average of all three set points showed a similar association (*r* = −0.32; −0.53 to −0.09; *P* = 0.004). Dawn set points (*r* = −0.26; *P* = 0.024) and nighttime set points (*r* = −0.23; *P* = 0.044) showed the same direction. Cycles with an increase of at least 0.5 °C in this average had 5.2 min less deep sleep per night than baseline, compared with a 1.5-min increase in other cycles.

For peak comparisons, we selected each cycle’s warmest three-night setting and lowest three-night total sleep separately within days −14 to −1, then expressed both relative to baseline. Larger nighttime set point increases accompanied greater total-sleep reductions (*r* = −0.28; 95% CI, −0.47 to −0.07; *P* = 0.006; 92 cycles from 45 women); the corresponding association for the average of all three set points was uncertain (*r* = −0.16; −0.35 to 0.05; *P* = 0.12). The nighttime set point slope corresponded to 3.6 min greater total-sleep loss per 1 °C increase. Repeatedly selecting one random cycle per woman yielded similar correlation estimates (200 draws; median *r* = −0.30 to −0.27 for deep sleep across all three set points and their average, and −0.22 for nighttime set points and total sleep). Peak-change comparisons showed no clear associations with heart rate, breathing rate, WASO, or awakenings lasting at least 5 min. Wrist temperature and HRV had limited coverage, with 17 and 27 qualifying cycles, respectively. All *P* values are uncorrected.

## Discussion

Women’s programmed water temperatures indicated a preference for warmer sleeping conditions late in the luteal phase. Bedtime set points for water circulating through the mattress cover were 0.78 °C higher during the final five nights before menstruation than during the comparison window 15–20 days before menstruation. The cohort rise in programmed temperatures occurred approximately 4–5 days after the rises in heart rate and wrist temperature. Integrating commercially available temperature-controlled mattress covers with wearable monitoring opens a new window onto the relationship between menstrual physiology and thermal preference, linking the sleeping temperatures women choose with repeated measurements of sleep and physiology across cycles in their own homes.

Menstrual variation in thermoregulation provides a plausible basis for warmer choices. Laboratory studies have documented higher thresholds for shivering, sweating, and cutaneous vasodilation during the luteal phase, alongside changes in clothing selection during cold exposure (7, 14, 15), although findings for cold sensation vary across experimental conditions (7, 17). Understanding these preferences during sleep is particularly relevant because sleep disruption is an important component of menstrual variation. Objective home recordings show that sleep shortens in the final week before menstruation (2). Adequate sleep supports overall health (21), and controlled thermal interventions have increased deep sleep, demonstrating that the sleeping thermal environment can influence sleep architecture (11, 13). Establishing which temperatures women choose, when those choices change, and how they relate to sleep provides a foundation for testing whether temperature control can mitigate menstrual sleep disruption.

The physiological and sleep changes that accompanied these choices agree in direction with prior wearable (18, 19) and polysomnographic (3–5) studies. Wrist temperature, heart rate, and breathing rate rose during the luteal phase in more than 90% of women, and REM sleep fell in 72%. The luteal rise in sleeping heart rate was smaller in older women (Fig. S4), which may reflect age-related declines in luteal ovarian hormones (22).

The 4–5-day lag between physiological and behavioral change may have several sources. Women may perceive a change in thermal comfort only after it has accumulated over several nights, or act on it only after a delay: schedules recurred by default, and set points changed on only 8–17% of consecutive-night comparisons. The rise in set points also coincided with the late luteal phase, when premenstrual symptoms typically emerge, so symptoms rather than temperature alone may have prompted warmer settings. Daily ratings of thermal comfort and symptoms would distinguish these explanations. Set points then shifted back around menstruation, with cooling changes outnumbering warming changes by day −3 for nighttime set points and by menstrual day 2 for bedtime set points, consistent with the decline in progesterone and body temperature at the end of the luteal phase (7).

The exploratory cycle-level findings connect the magnitude of luteal sleep change with the magnitude of temperature preference change. Cycles with greater deep-sleep losses in the final premenstrual week showed larger increases in chosen water temperatures relative to their own follicular baseline. This direction was consistent across bedtime set points, nighttime set points, dawn set points, and their average. Greater peak reductions in total sleep likewise accompanied larger increases in nighttime set points, although the association with the three-set-point average was uncertain. These patterns suggest that the degree of warmth seeking may track how strongly sleep is affected during a particular luteal phase. The larger programmed increases may reflect a stronger perceived need for warmth in cycles with more pronounced changes in sleep physiology, a hypothesis that requires direct measurements of thermal sensation and comfort.

Repeated observations under habitual home conditions strengthen the behavioral relevance of these findings, but several limitations constrain interpretation. Menstrual phases were estimated from self-reported bleeding records without ovulation or hormonal confirmation, and sleep stages were wearable estimates. Wrist and outbound water temperatures did not directly measure core temperature, sleep-surface temperature, or heat transfer. Thermal sensation, menstrual symptoms, room conditions, and bedding were unmeasured, and consumer-device users may not represent the wider population. The exploratory analysis treated cycles as independent observations and reported uncorrected *P* values. Similar correlations when each woman contributed one cycle support the stability of the estimates, while uncertainty from multiple comparisons and unmeasured shared influences remains. Temperature maxima and total-sleep minima were also selected separately and need not have occurred on the same nights. These observations cannot establish whether greater sleep disruption elicited greater warmth seeking or whether other pathways contributed to their association.

Programmable mattress covers and wearable monitoring now provide a practical means to connect thermal choices with sleep physiology over repeated cycles and to test interventions in the environment where those choices occur. By identifying the temperatures women choose and when those preferences change, the present findings provide concrete schedules against which controlled interventions can be compared. The 4–5-day gap between cohort physiological rises and warmer choices motivates testing whether temperature adjustments should begin earlier. The association between larger warming steps and greater sleep loss further motivates testing whether a schedule’s benefit depends on the degree of luteal sleep disruption. Randomized controlled studies should therefore manipulate the magnitude and timing of bedtime set points, nighttime set points, and dawn set points across confirmed menstrual phases, while measuring thermal comfort and objective sleep. The priority is to determine which specific overnight temperature schedules reduce nocturnal waking and preserve total sleep, REM sleep, and deep sleep during the luteal phase.

## Materials and Methods

### Study Population

We analyzed existing data from 318 adult women who used a consumer sleep application, synced data from a consumer wearable to it and logged menstrual flow (31,594 nights, June 2025 to November 2026). Menstrual flow was self-reported, entered by each woman in a third-party cycle-tracking app. Women who logged any contraceptive use were excluded, to include only naturally cycling women.

### Data Sources

Sleep stages, heart rate and breathing rate came from Apple Watch, Oura Ring, Whoop and Garmin wearables, and heart rate variability and wrist temperature from Apple Watch alone. For the 157 women on the mattress cover, the device logged movement, from a piezoelectric sensor in the cover beneath the upper back, the programmed schedule and *outbound water temperature*, the temperature of the water as it leaves the bedside tower, just after heating or cooling, to circulate through tubes in the foam cover directly beneath the sleeper. Water temperature was averaged over the first and second halves of each night’s main sleep record. The night is divided into time-blocks (bedtime, night, dawn and an optional wake block), and a *setpoint* is the water temperature a woman programs for a block (10 to 45 °C) in the sleep system’s companion mobile app. Each woman set a recurring schedule and could change any setpoint for one night or for every night until changed again; we used the setpoints that applied on each night, including any one-night changes. A *setpoint change* was a block whose setpoint differed by 0.1 °C or more from the same block the previous night, a *warming change* if higher and a *cooling change* if lower, each block counted separately. *Manual changes* were in-app adjustments during the night, apart from the schedule. *Temp control* was the mean of the bedtime, night and dawn setpoints.

### Cycle Placement

A period began on a logged flow day with no flow logged in the previous 10 days. Nights were numbered back from the next period (days −25 to −1) and forward through the first 5 d of menses. Only cycles of 21 to 35 d were numbered back; nights in shorter or longer cycles were excluded, apart from their first 5 d of menses. The *luteal phase* was days −14 to −1. The *follicular phase*, from the start of menses to ovulation, was days 1 to 5 of menses together with days −25 to −15. Fig. S3 used the *follicular phase after menses*, days 6 to 14 counted forward from the start of the period. The *late luteal window* was days −5 to −1, and the *mid-cycle reference* was days −20 to −15, which contains no luteal days. Each night was counted in one cycle only. Because a cycle’s first 5 nights were its menses days, counting back reached day −23 in a 28-d cycle and day −25 only in cycles of 30 d or more; days a shorter cycle could not reach were left empty, not filled from the previous cycle. As a check, nights were also counted forward from the start of the period for days 1 to 14 (*two-anchor axis*, Figs. S1, S2 and S4) and for days 1 to 30 (Figs. 5, 6 and S5).

### Statistical Analysis

Each night was expressed relative to the woman’s own mean, and each woman counted once in every average. A woman’s mean was taken over all her placed nights (days −25 to 5); using the mean of her cycle-day means instead left the rise and peak days unchanged. Women entered an analysis with 10 or more nights of that signal, curve points required 100 or more nights, phase contrasts 3 or more nights in each window and per-woman shifts 5 or more nights in each phase (Table S1). Curves were smoothed over 7 d with 95% bands from bootstrap resampling of women. Phase contrasts used each woman’s mean in each window (3 or more nights in each), with 95% CIs from 2,000 bootstrap resamples of women and P values from a one-sample t test. Sensitivity analyses repeated the phase contrasts with menses nights also restricted to cycles of 21 to 35 d and with days −25 to −15 alone as the reference (Table S3). To ask whether per-woman shifts reflected real differences between women rather than noise, each woman’s cycles were split into alternate halves and her shift computed in each (3 or more nights per phase in each half); agreement was the correlation of the two halves across women, with one-sided *P* from 1,000 bootstrap resamples of women (Table S4). The lag was the shift of the cohort temp control curve that best lined up with the cohort curve for each signal. Temp control was shifted from −7 to 7 d in 0.1 d steps by linear interpolation, and every shift was scored by its correlation with the signal over the same days, −18 to −3, so the search was symmetric and each shift was compared on the same nights. A positive lag means temp control changed later. Heart rate variability, total sleep, REM sleep and deep sleep fall in the luteal phase, so their curves were sign-flipped before matching. Lags used only women with 10 or more nights of both signals, with 95% CIs from 1,000 bootstrap resamples of women, both curves resampled together; a lag was not placed when its interval reached the edge of the search range. Rise and peak days were the day each curve last crossed above zero before its peak and its highest day, with 95% CIs from the same resamples. Per-woman lags applied the same matching to each woman’s own curves (20 or more days with both signals). Chance was set by repeating the per-woman matching 1,000 times against surrogate temp control series with the same day-to-day smoothness as each woman’s own (phase randomization), and one-sided *P* was the share of repeats with at least as many women whose temp control trailed. Between women, each woman’s luteal minus follicular change in temp control (5 or more nights in each phase) was compared with her luteal shift in each signal by Spearman correlation, with 95% CIs from 1,000 bootstrap resamples of women and the smallest correlation detectable with 80% power at a two-sided alpha of 0.05. Within women, temp control and each signal were centred on the woman’s own mean and then on the cohort mean for that cycle day. The night-level slope of each signal on temp control (women with both recorded on 10 or more of the same nights), and the slope of the change in temp control over 3 nights on the mean of each signal over the preceding 3 nights, carried 95% CIs from 1,000 bootstrap resamples of women. Setpoint changes were expressed as the percentage of compared nights with a change, with changes and nights pooled across women and summed over the 7-day window, so that, unlike the other curves, each woman contributed in proportion to her number of compared nights; Fig. S6 instead averaged each woman’s own percentage, so each woman counted once. Absolute curves added the cohort mean of the women’s means to each woman’s centred values. Cycle-level analyses required 10 or more luteal nights of both measures.

## Ethics

All users agreed to the application’s terms of use, which permit their de-identified data to be used for research and publication aimed at improving the understanding of sleep. Analyses were conducted on existing records that were de-identified prior to analysis. Investigators had no contact with users and no access to identifying information. The study protocol was reviewed by Sterling IRB (IRB ID 17943; Protocol ORION-RDR-001) and determined to be exempt under 45 CFR 46.104(d)(4).

## Supplementary Information

**Fig. S1.**
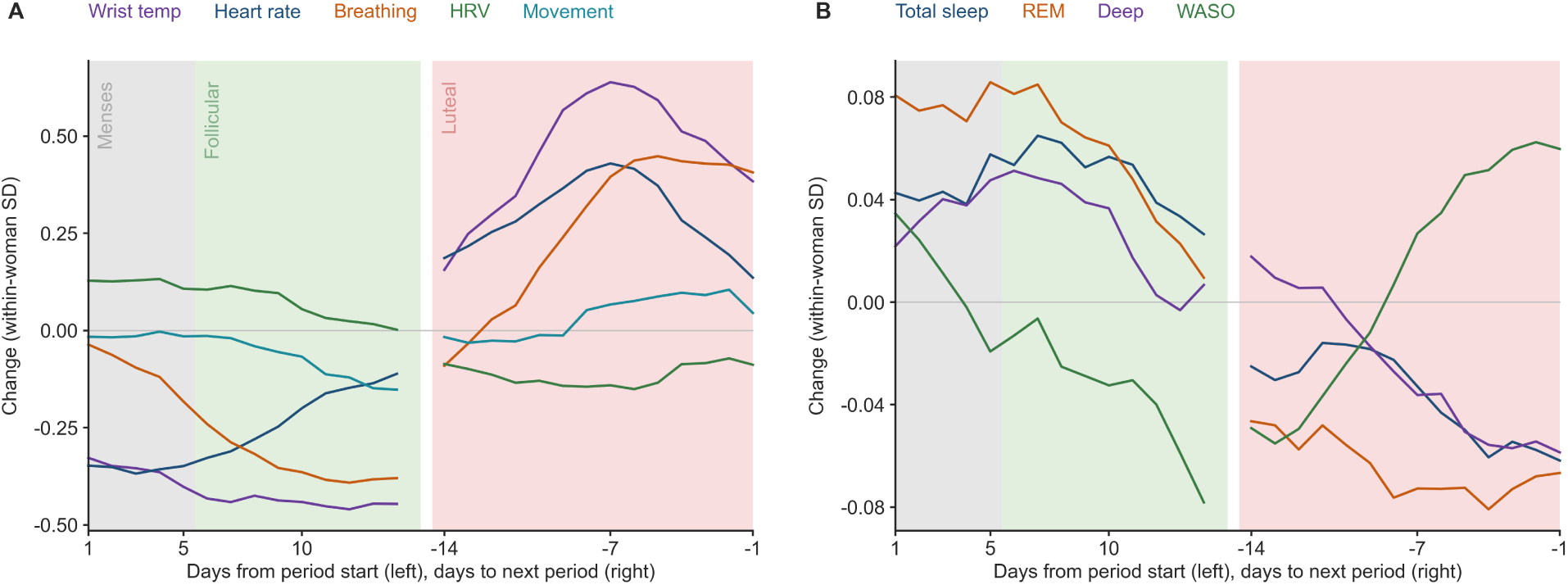
Fig. 1 on a two-anchor cycle axis. Days 1 to 14 are counted forward from the start of the period (grey, menses, days 1 to 5; green, follicular phase after menses, days 6 to 14) and days −14 to −1 back from the next period (pink, luteal). The two halves approximate a 28-day cycle and meet near ovulation; smoothing does not cross the gap between them, and the grey line marks zero change. Each night appears once; in cycles shorter than 28 days, nights that fall in both halves are assigned to the luteal half. Otherwise as Fig. 1.

**Fig. S2.**
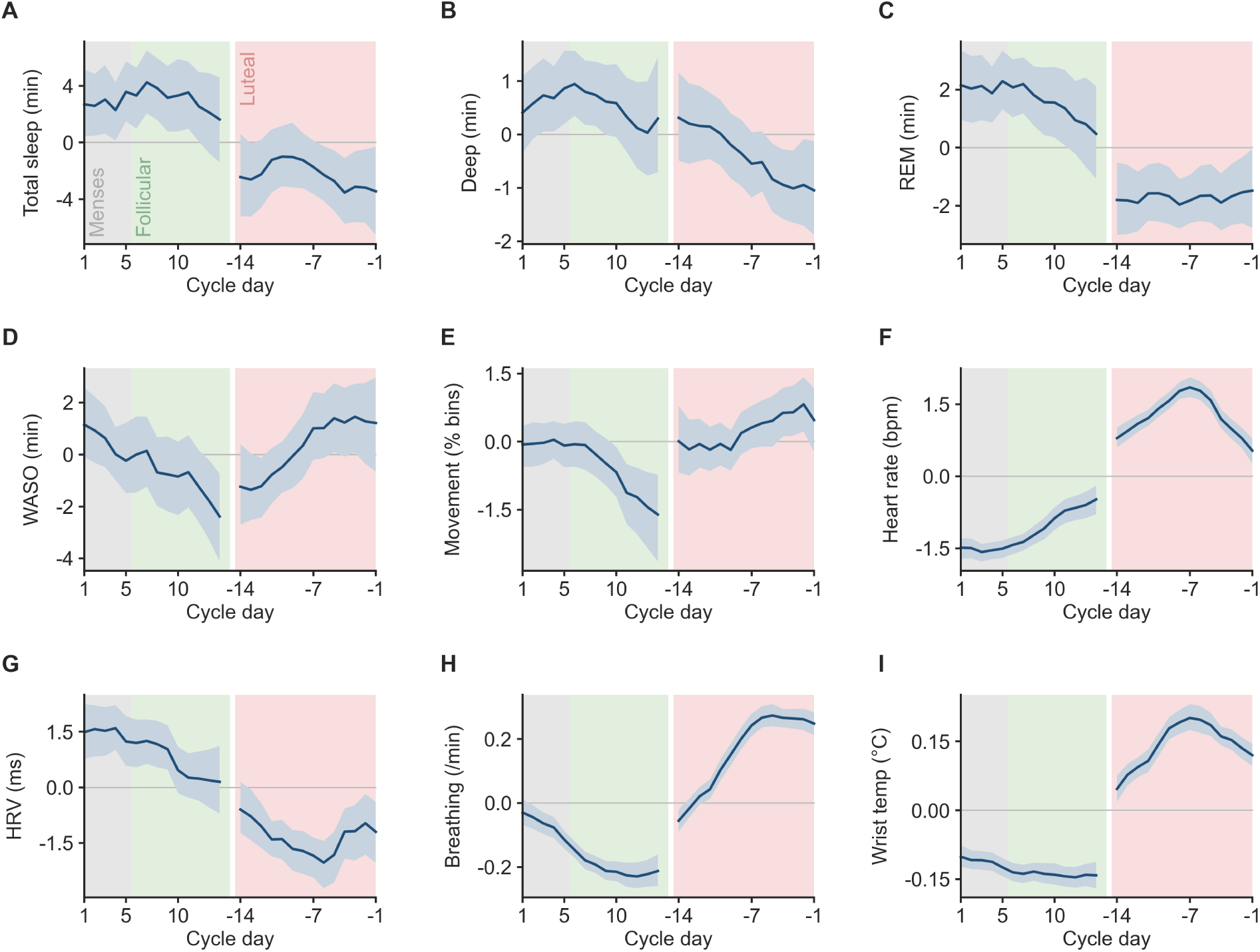
Fig. 2 on a two-anchor cycle axis. (A) Total sleep, (B) deep sleep, (C) REM sleep, (D) WASO, (E) bed movement, (F) sleeping heart rate, (G) HRV, (H) breathing rate and (I) wrist temperature, in the units of Fig. 2. Axis, shading and smoothing as in Fig. S1; otherwise as Fig. 2.

**Fig. S3.**
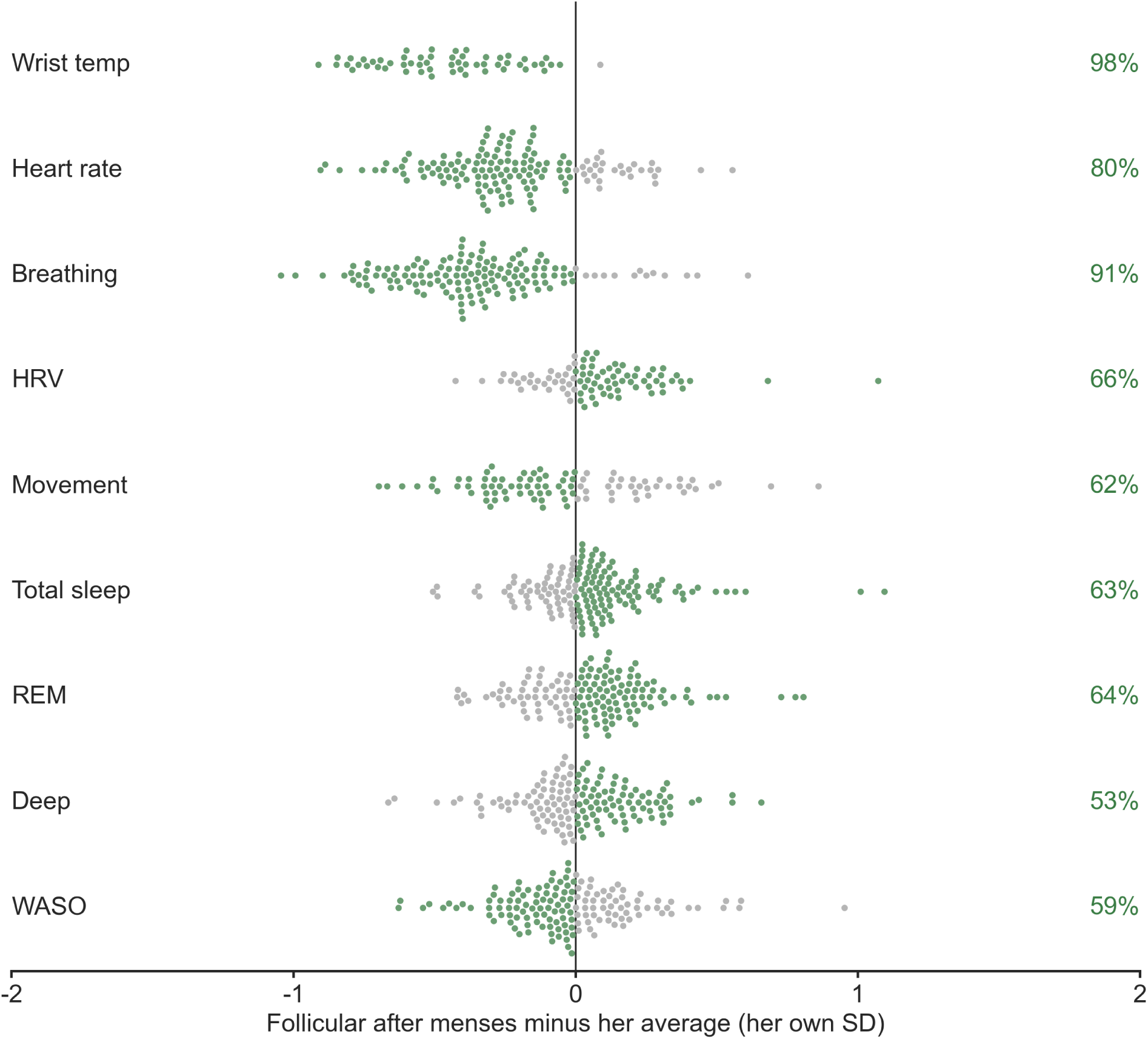
Direction of each woman’s shift in the follicular phase after menses. Each dot is one woman, her mean over days 6 to 14 counted forward from the start of the period, excluding nights within 14 days of the next period (at least 5 nights), minus her mean over all her nights from day −25 to day 5, divided by her own night-to-night SD. Green, a shift opposite to the expected luteal direction (lower wrist temperature, heart rate, breathing rate, movement and WASO; higher HRV, total sleep, REM sleep and deep sleep); grey, a shift in the luteal direction or no shift. Percentages at right give the share of women in each row shown in green. Dots placed as in Fig. 3. Women per row, 56 for wrist temperature, 143 for heart rate and breathing rate, 87 for HRV, 90 for movement, 158 for total sleep and 146 for REM sleep, deep sleep and WASO.

**Fig. S4.**
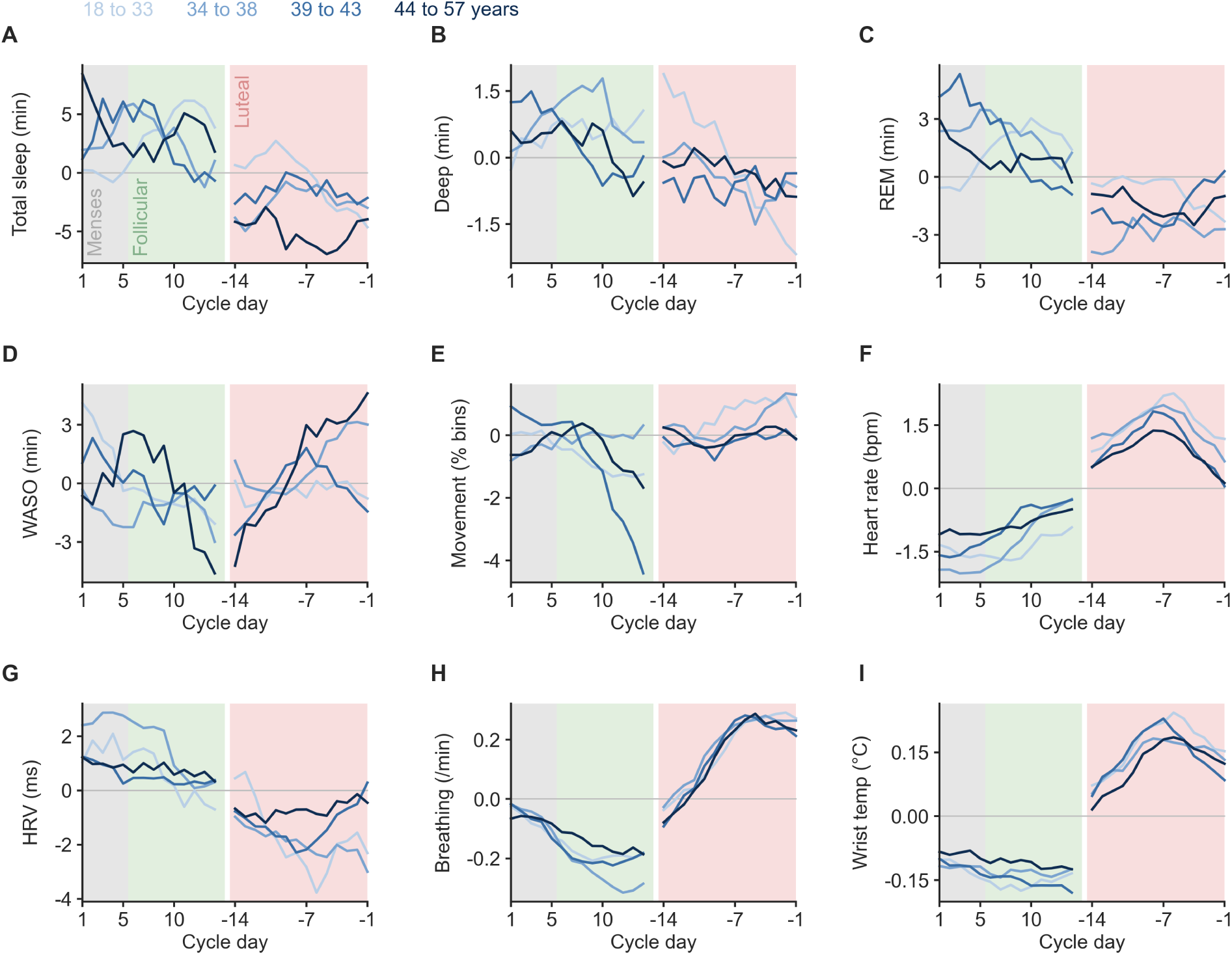
Physiological and sleep signals across the menstrual cycle by age. The panels of Fig. S2 split into quartiles of each woman’s median age over her nights (cut points 33.4, 38.4 and 43.7 years; labels rounded to whole years; 79 to 80 of the 318 women per quartile; light to dark blue, youngest to oldest). Each value is the change from the woman’s own mean in the units of Fig. 2, averaged across women in the quartile and smoothed with a centred 7-day moving average; confidence bands are omitted for legibility. Axis and shading as in Fig. S1. Each panel includes only women with at least 10 nights of that measure, from 15 to 52 women per quartile.

**Fig. S5.**
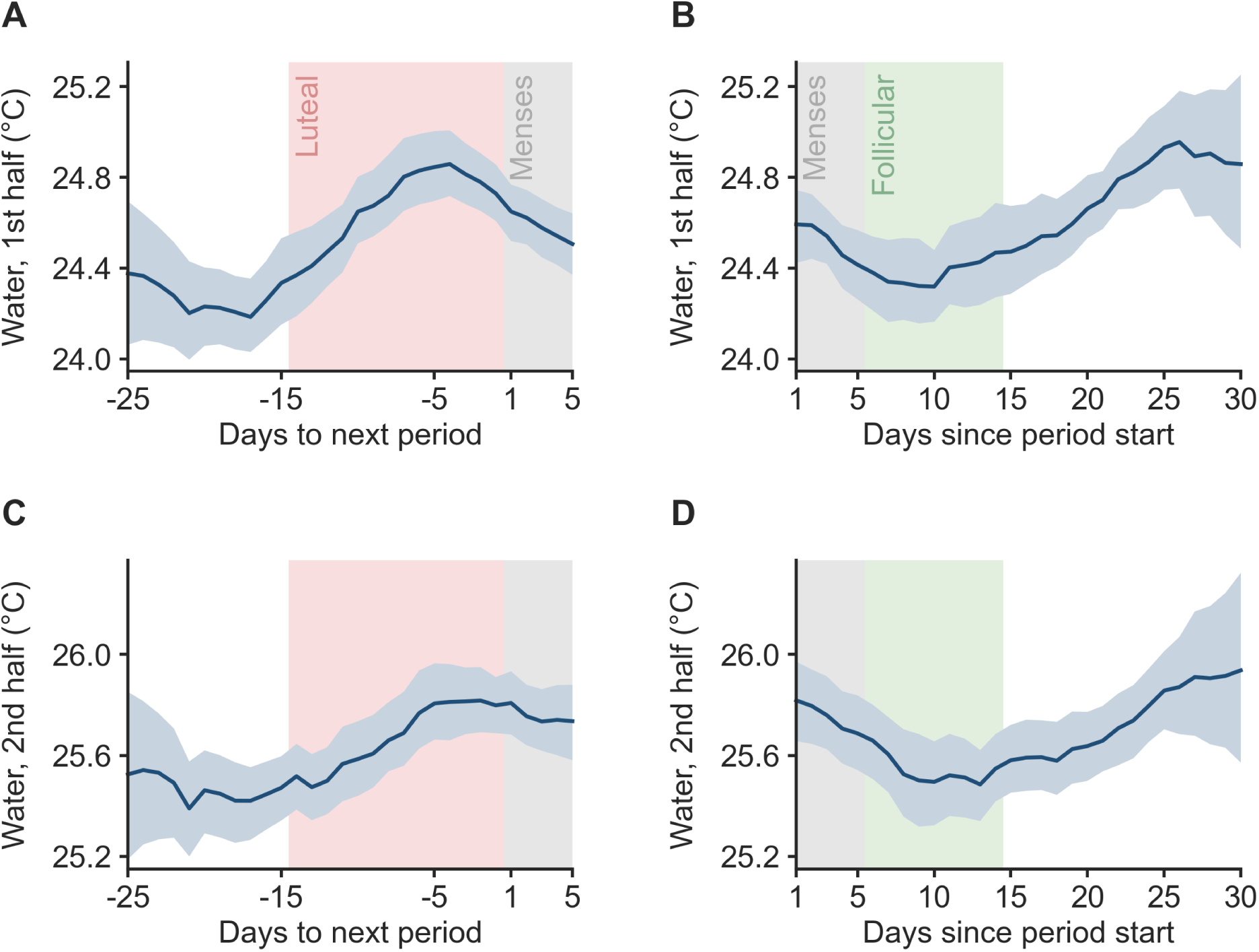
Absolute outbound water temperature across the menstrual cycle. Water temperature in (A and B) the first half and (C and D) the second half of the night, in °C, shown as each woman’s change from her own mean added to the mean of all women’s means, so that each woman carries equal weight (116 to 117 women). Bands show 95% bootstrap intervals (500 resamples of women). Left, days counted back from the next period; right, days counted forward from the start of the period; shading as in Fig. 5. Panels in each row share one scale.

**Fig. S6.**
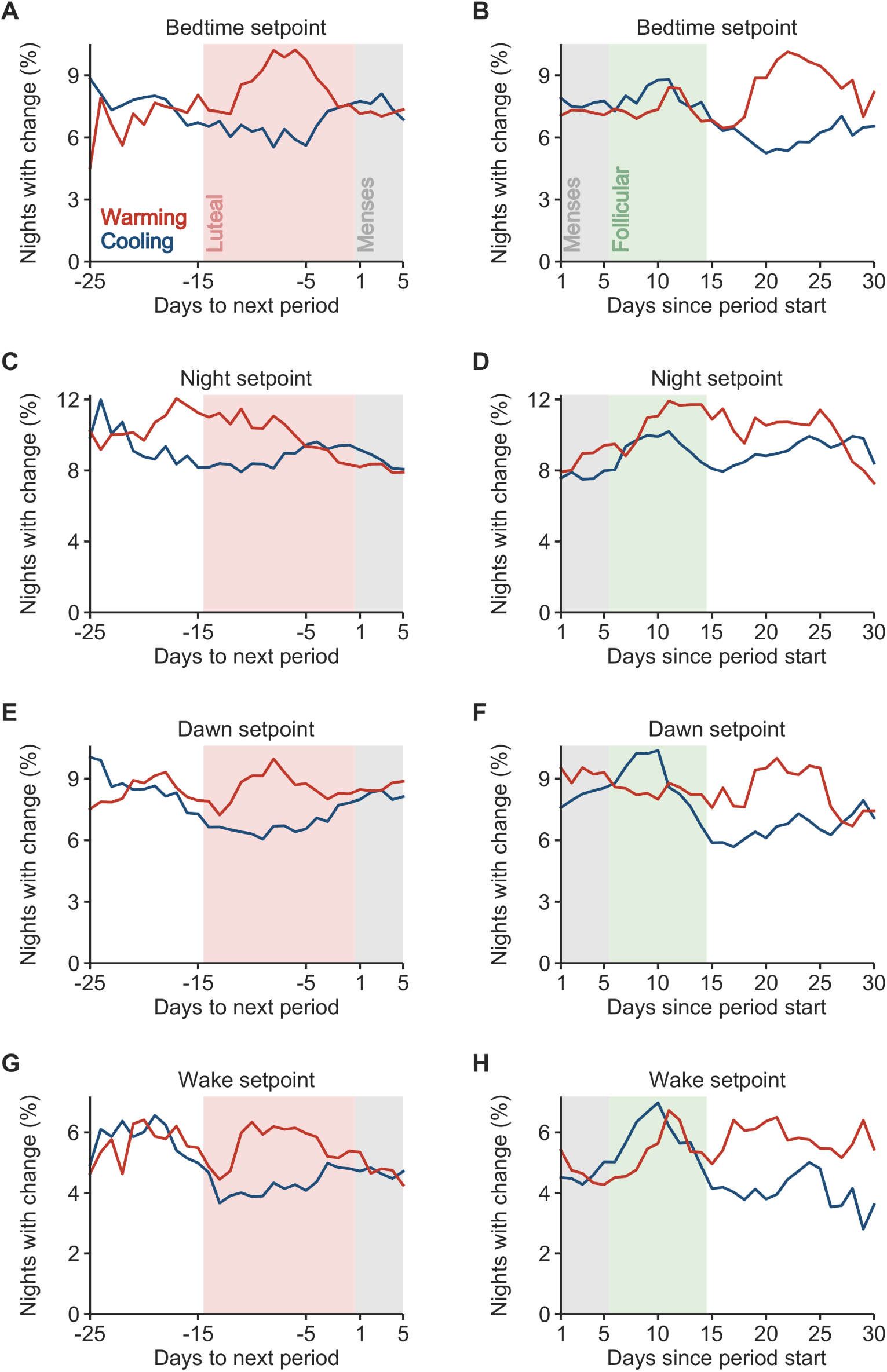
Night-to-night set point changes with each woman weighted equally. As in Fig. 6, but each point is the mean across women of each woman’s percentage of nights with a warmer (red) or cooler (blue) starting temperature over a centred 7-day window (truncated at the axis ends; women with at least 3 compared nights in the window, 39 to 115 women per point), shown where the window holds at least 100 compared nights. Left, days counted back from the next period; right, days counted forward from the start of the period; shading as in Fig. 5. Panels in each row share one scale.

**Fig. S7.**
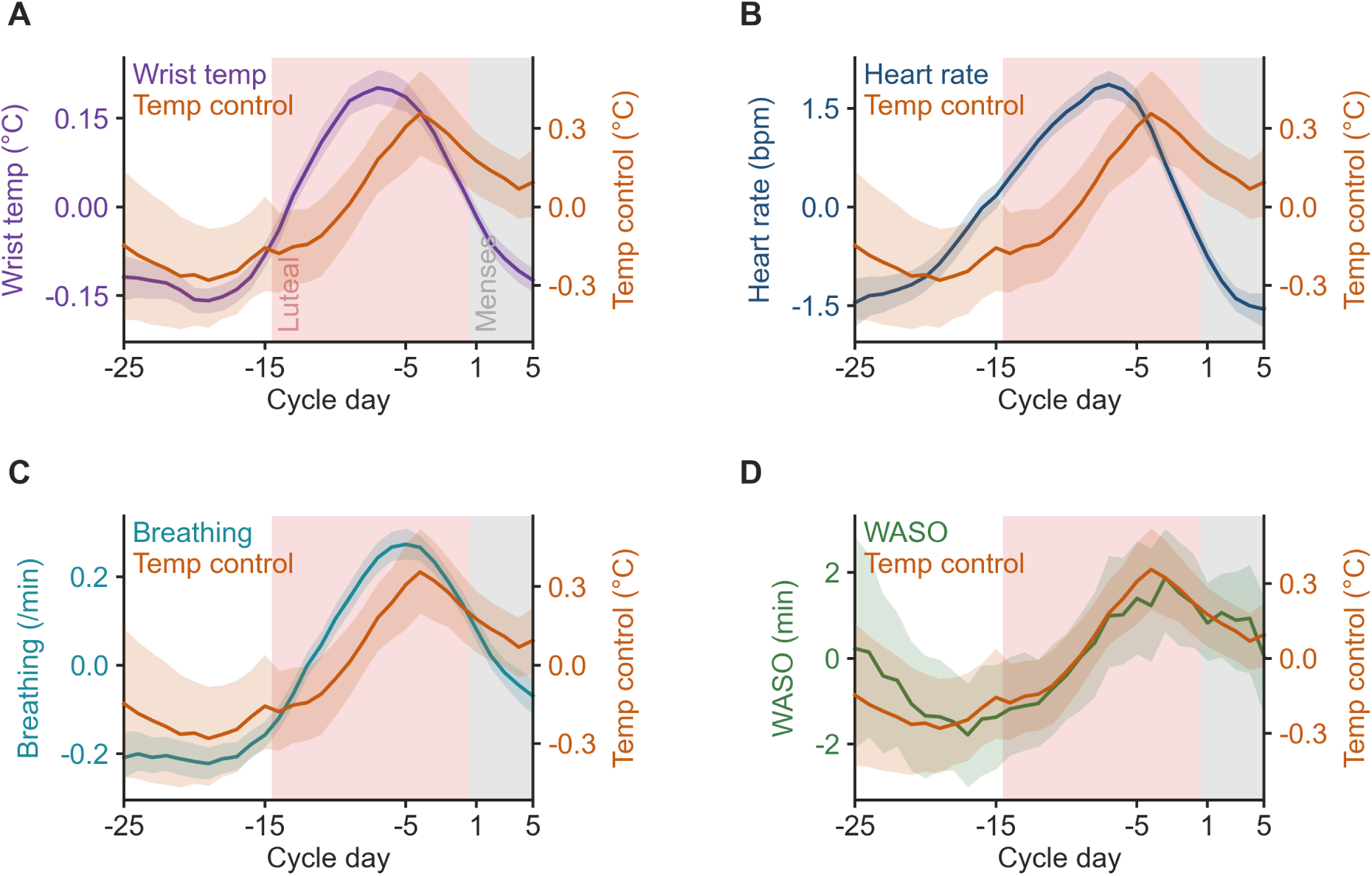
Programmed bed temperature alongside body temperature, heart rate, breathing rate and night waking in all eligible women. As Fig. 7, but each curve includes every woman with at least 10 nights of that signal, so the signal and temp control curves come from partly different women. (A) Wrist temperature (68 women), (B) sleeping heart rate (165), (C) breathing rate (169) and (D) WASO (168); temp control (orange, right axes), 121 women, is the same curve in every panel. Rise and peak days are not marked.

**Table S1.** Women and nights behind each measure.

|  |  |  | **Women** |  |  |
| **Measure** | **Source** | **Nights** | **Any** | **10+ nights** | **5+ each phase** |
|---|---|---|---|---|---|
| **Cohort** | All devices | 31,594 | 318 |  |  |
| *Wearable* |  |  |  |  |  |
| Total sleep | Apple Watch, Oura, Whoop, Garmin | 26,550 | 260 | 182 | 170 |
| REM, deep sleep and WASO | Apple Watch, Oura, Garmin | 23,549 | 243 | 168 | 157 |
| Heart rate | Apple Watch, Oura, Whoop, Garmin | 23,175 | 247 | 165 | 155 |
| Heart rate variability | Apple Watch | 13,786 | 188 | 106 | 95 |
| Breathing rate | Apple Watch, Oura, Whoop | 22,473 | 247 | 169 | 157 |
| Wrist temperature | Apple Watch | 9,741 | 110 | 68 | 64 |
| *Mattress cover* |  |  |  |  |  |
| Movement | Ballistic sensor | 7,464 | 157 | 117 | 111 |
| Outbound water temperature | Mattress cover | 7,467 | 157 | 117 | 111 |
| Temp control | Mattress cover | 7,870 | 160 | 121 | 117 |

Any, women with at least one night. Women with 10 or more nights (10+ nights) entered the curves and lags, and women with 5 or more nights in both the luteal and the follicular phase (5+ each phase) entered the per-woman shifts (Fig. 3). Each wearable night came from the single device with the most sleep that night. Temp control counts every night with a preprogrammed schedule, including nights without recorded sleep on the mattress cover.

**Table S2.**
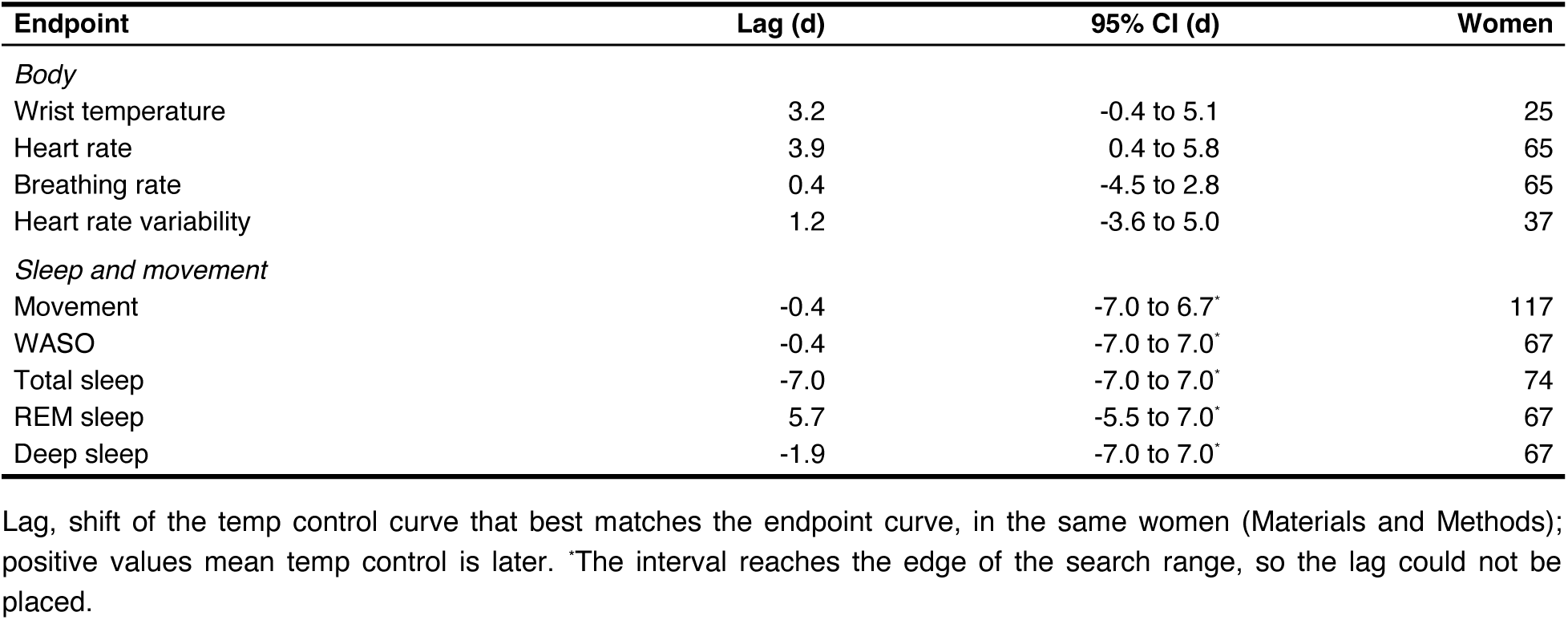
Lag of temp control behind each endpoint in the same women.

**Table S3.** Luteal minus follicular change, with menses handled two alternative ways.

| **Measure** | **Regular cycles only** | **No menses in reference** |
|---|---|---|
| Wrist temperature (°C) | 0.26 (0.22 to 0.30) | 0.29 (0.26 to 0.32) |
| Heart rate (bpm) | 2.3 (2.0 to 2.5) | 1.9 (1.7 to 2.2) |
| Breathing rate (breaths/min) | 0.31 (0.27 to 0.36) | 0.37 (0.33 to 0.42) |
| Heart rate variability (ms) | -2.0 (-2.7 to -1.2) | -1.9 (-2.8 to -1.1) |
| REM sleep (min) | -2.8 (-4.1 to -1.5) | -3.1 (-4.6 to -1.7) |
| Total sleep (min) | -4.1 (-6.7 to -1.2) | -4.9 (-7.9 to -2.0) |
| Deep sleep (min) | -0.9 (-1.8 to 0.0) | -0.9 (-1.8 to 0.0) |
| WASO (min) | 1.1 (-0.3 to 2.5) | 1.8 (0.1 to 3.5) |
| Temp control (°C) | 0.40 (0.18 to 0.62) | 0.41 (0.20 to 0.63) |

Mean luteal (days -14 to -1) minus follicular change, one value per woman, with 95% CI. Regular cycles only, follicular = days 1 to 5 and -25 to -15 as in the text, with menses nights kept only from cycles of 21 to 35 d. No menses in reference, follicular = days -25 to -15. 62 to 168 women per cell.

**Table S4.** Did each woman’s luteal shift repeat across her own cycles?

| **Measure** | **Women** | **Halves agree (r)** | **P** |
|---|---|---|---|
| Wrist temperature | 53 | 0.42 | 0.001 |
| Heart rate | 127 | -0.10 | 0.78 |
| Breathing rate | 129 | 0.17 | 0.05 |
| Heart rate variability | 79 | 0.05 | 0.34 |
| REM sleep | 129 | 0.20 | 0.03 |
| Total sleep | 140 | -0.09 | 0.82 |
| Deep sleep | 129 | -0.02 | 0.57 |
| WASO | 129 | -0.12 | 0.81 |
| Movement | 60 | 0.45 | 0.003 |

Each woman's cycles were split into alternate halves and her luteal minus follicular shift computed in each. Halves agree, correlation of the two halves across women; a positive, significant value means women differ in their shift beyond night-to-night noise. One-sided P from 1,000 bootstrap resamples of women.

**Table S5.** Does a woman’s bed warming track her luteal shift?

| **Signal** | **r** | **95% CI** | **Women** |
|---|---|---|---|
| Wrist temperature | +0.34 | -0.09 to 0.67 | 25 |
| Heart rate | -0.05 | -0.30 to 0.20 | 65 |
| Breathing rate | +0.12 | -0.11 to 0.36 | 64 |
| Heart rate variability | +0.05 | -0.31 to 0.42 | 35 |
| Total sleep | +0.06 | -0.18 to 0.30 | 73 |
| Deep sleep | +0.19 | -0.10 to 0.44 | 67 |
| REM sleep | 0.00 | -0.26 to 0.23 | 67 |
| WASO | -0.05 | -0.29 to 0.18 | 67 |
| Movement | +0.08 | -0.09 to 0.26 | 111 |

Spearman correlation between each woman's luteal minus follicular change in temp control and her shift in the signal (5 or more nights in each phase), with 95% CI from 1,000 bootstrap resamples of women. With about 65 women, only correlations of about 0.34 or stronger could be detected with 80% power (0.54 for wrist temperature, 25 women).

